# PepLocus: direct, splice-aware, and error-tolerant peptide-to-genome mapping at scale

**DOI:** 10.64898/2026.12.21.775766

**Authors:** Qussai Abbas, Eva Ayla Schröder, Mathias Wilhelm

**Affiliations:** Computational Mass Spectrometry, Technical University of Munich, Freising, Germany; Munich Data Science Institute (MDSI), Technical University of Munich, Garching, Germany

**Keywords:** proteogenomics, peptide-to-genome mapping, mass spectrometry, splice junctions, genome annotation

## Abstract

The growing number of proteomic datasets and increasing adoption of de novo peptide sequencing call for efficient tools that map millions of peptides to genomes in proteogenomic studies. Existing approaches, however, are often computationally demanding, rely on predicted gene models or offer limited support for splice junctions and sequence uncertainties. We present PepLocus, a standalone tool combining six-frame matching with splice-aware, approximate and uncertainty-aware mapping. We evaluated PepLocus on five bacterial and nine crop genomes with database-derived (FragPipe) and de novo-derived (Casanovo) peptides. Splice junctions raised exact coverage of 1.74 million crop FragPipe peptides from 87.3% to 99.97% with annotations and 99.72% with RNA-seq alone, and approximate matching raised crop Casanovo coverage from 8.5% to 16.7%. Localization ambiguity decreased with peptide length. Exact mapping of about three million Casanovo peptides against each crop genome (0.3-4.2 Gb) took a median of 20 minutes. PepLocus was fastest in all benchmarks, matching the exhaustive search of SeqKit while running 4-12 times faster, whereas MMseqs2 and TBLASTN missed placements. PepLocus thus provides a scalable framework for integrating proteomic evidence with genome assemblies, including unannotated regions.

## 1. Introduction

Mass spectrometry-based proteomics provides experimental evidence for the protein-coding potential of genomes. A peptide identified by mass spectrometry can help confirm a predicted exon, highlight discrepancies in predicted gene structures, or reveal a coding region missing from a gene annotation [1]. Exploiting this information requires linking peptide sequences to their potential genomic origins [2]. This is particularly relevant for non-model organisms, where a genome assembly may be available long before its genes have been reliably annotated and a reference proteome is available.

In conventional proteogenomic analyses, peptides are matched to reference proteins, and their genomic coordinates are inferred from the corresponding gene models. This approach depends on accurate gene annotations. Missing exons, unannotated transcripts and alternative reading frames can limit the recovery of peptide evidence.

De novo peptide sequencing makes efficient genomic mapping even more important, as it can generate millions of candidate sequences independently of reference proteomes [3]. However, incomplete fragmentation and limited spectral information can introduce uncertainties in amino acid identity and residue order [4]. Swaps of two adjacent residues, for instance, preserve the precursor mass and may remain unresolved without informative fragment ions.

Several tools map peptides to genomes, but they differ in input requirements, mapping strategies and practical applicability. Early approaches such as PepLine and Peptimapper use short sequence tags from tandem mass spectra within multistep proteogenomic workflows [5, 6]. The Proteogenomic Mapping Tool searches genomes directly but is restricted to exact, contiguous matches and is no longer accessible [7]. Other tools, including PGx and PoGo, project peptides onto the genome through reference proteins and their gene annotations [8, 9]. To our knowledge, none of these tools combines direct mapping of millions of peptides to genome assemblies with splice-junction support, tolerance of single-residue differences and reporting of all alternative genomic locations.

To address these limitations, we developed PepLocus, a tool that maps peptides directly to genome assemblies. It combines six-frame translation with spliced sequences reconstructed from gene annotations or RNA-seq alignments. Peptides without an exact placement are, by default, searched for single-residue substitutions, insertions, deletions and adjacent swaps, and a sensitive mode searches all peptides to reveal closely related loci. Low-confidence residues can be matched by mass rather than by sequence. By distinguishing match types and reporting their genomic structure, PepLocus helps interpret peptide evidence independently of the identification strategy.

We evaluated PepLocus with database-derived and de novo peptide sequences across five bacterial and nine crop genomes, assessing mapping coverage, splice evidence, approximate matching, localization ambiguity and runtime. Splice junctions from RNA-seq alone enabled exact mapping of 99.72% of database-derived crop peptides, and approximate matching raised the coverage of unfiltered de novo sequences, although many placements of short sequences arose by chance. The exact mapping of about three million peptides to crop genomes of 0.3 to 4.2 gigabases (Gb) took a median of 20 minutes per crop on eight threads, and complete bacterial runs finished within seconds. PepLocus also supports peptide-to-protein mapping, achieving a median 13.8-fold speedup over ProteoMapper while producing identical results. Across four benchmark datasets, PepLocus recovered the same genomic placements as an exhaustive six-frame search with SeqKit while running 4-12 times faster. MMseqs2 recovered 93.4-98.5% of these placements across all four datasets, while TBLASTN recovered 90.1-99.8% across the two bacterial datasets tested.

## 2. Materials and methods

### 2.1. Exact and splice-aware peptide mapping

PepLocus first normalizes input peptides: sequences are converted to uppercase, supported modification annotations enclosed in square brackets or parentheses and signed mass shifts are removed, and duplicate normalized sequences are collapsed. Only the 20 standard amino acids are accepted, and peptides shorter than a user-defined minimum length are excluded. Isoleucine (I) and leucine (L) are treated as equivalent during mapping because they have identical masses, but the output retains the input sequence of each peptide and the genomic translation of each placement. The processed peptide sequences are then indexed in a multi-pattern Aho-Corasick automaton [10].

To map peptides to genomic locations, PepLocus reads the genome assembly in overlapping DNA chunks with a default length of 2 megabases (Mb), which are processed in parallel. The overlap ensures that peptides spanning chunk boundaries are detected. Each chunk is translated in all six reading frames using a selectable NCBI translation table, and the resulting amino acid sequences are searched with the Aho-Corasick automaton, allowing all input peptides to be matched simultaneously in a single pass through each translated sequence. No start codon or open reading frame is required, so peptides can also be placed outside annotated coding regions. The identified matches are then converted to genomic coordinates, with each distinct placement reported only once, and every placement is verified by translating its genomic sequence. All exact placements are exported in BED12 format. The same automaton can also be searched against a protein sequence database in FASTA format, instead of or in addition to the genome assembly.

As trypsin is the most widely used proteolytic enzyme in bottom-up proteomics, PepLocus also generates a separate track of placements with tryptic-compatible boundaries, while the complete track retains all placements. By default, cleavage is expected after lysine (K) or arginine (R), except when followed by proline (P), with no limit on missed cleavages. Potential protein termini also count as compatible boundaries: a peptide starting with methionine, a peptide that follows a methionine and starts with A, C, G, P, S, T or V (initiator methionine removal), and a peptide followed directly by a stop codon in the same reading frame (protein C-terminus).

In eukaryotic genomes, coding sequences (CDSs) are often interrupted by introns, so peptides spanning exon junctions cannot be mapped to contiguous genomic sequences. To place these peptides, PepLocus uses splice junctions from gene annotations, RNA-seq alignments or both. From a GTF/GFF annotation file, junctions are extracted between consecutive exons of each transcript, using CDS features when exons are absent. Transcripts with features on multiple contigs or strands are skipped. From RNA-seq alignments in BAM format, each junction requires by default at least two supporting alignments with a mapping quality ≥10, at least eight aligned bases on either side, and an intron length of 20-500,000 bp. Junctions from both sources are combined, and spliced sequences are reconstructed across up to four exons (three junctions, at most 1,000 paths per first junction) and searched in all three reading frames, which also places peptides with codons split across introns. Peptides that match a spliced sequence are reported as exact placements.

### 2.2. Approximate peptide mapping and uncertainty handling

Identified peptides do not always match their genomic origin exactly. Single amino acid differences can arise from biological sequence variation, genome assembly errors or errors in peptide identification. In de novo sequencing, insufficient fragment-ion evidence can also lead to two neighboring amino acids being assigned in the wrong order without altering the total peptide mass. To account for both types of difference, PepLocus performs approximate matching for peptides of at least nine residues, combining a one-edit search and an adjacent-swap search. The two searches are performed together but operate independently on the same peptides. For the one-edit search, each eligible peptide is divided into two nonoverlapping anchors, ensuring that at least one remains an exact contiguous match in the presence of a single amino acid edit. These anchors are indexed in a separate Aho-Corasick automaton, allowing candidate regions for all eligible peptides to be identified simultaneously by searching the translated genomic sequences. For a peptide of length L, candidate sequences of lengths L−1, L and L+1 are evaluated for exactly one amino acid substitution, insertion or deletion. Isoleucine-leucine differences are not counted as edits, and when an insertion or deletion can be placed at several equivalent positions within repeated residues, the range of possible positions is reported.

The adjacent-swap search considers swaps of two distinct neighboring residues, and its strategy depends on peptide length. For peptides containing 9-11 residues, all distinct single-swap sequence variants are indexed in an Aho-Corasick automaton. For peptides of at least 12 residues, two exact anchors separated by one unindexed residue are used, ensuring that at least one anchor remains unchanged after a swap. Anchor matches are subsequently verified against the full peptide sequence.

PepLocus provides two modes for approximate matching. In default mode, which limits the computational cost, it is applied only to peptides that remain without an exact placement after all enabled exact-mapping stages, including splice-aware mapping. When splice evidence is supplied, approximate matching also searches the reconstructed spliced sequences. In sensitive mode, it is applied to all eligible peptides, which can reveal closely related loci, for example within gene families, for peptides that otherwise appear uniquely mapped. Exact placements are identical in both modes. PepLocus also supports uncertainty-aware mapping, in which low-confidence residues are matched to the genome by mass rather than by sequence (Supplementary File 1).

### 2.3. Evaluation datasets

Raw tandem mass spectrometry (MS/MS) data for five bacterial strains were taken from the 14SPD dataset of Abele et al. [11], which contains one data-dependent acquisition liquid chromatography (LC)-MS/MS run for each of 318 bacterial strains (MassIVE dataset identifier MSV000096603). Of the 318 strains, these five were selected to span a range of genome sizes (Table 1). Their genome assemblies and reference annotations were retrieved from NCBI RefSeq [12].

**Table 1.** Bacterial and crop genomes, MS/MS spectra and peptide sets. Ordered by assembly size. Peptide numbers are distinct sequences of at least six residues after removal of modifications.

| Species and RefSeq assembly | Assembly [Gb] | Protein-coding genes | MS/MS spectra | FragPipe peptides | Casanovo sequences |
|---|---|---|---|---|---|
| *Lactococcus cremoris* (DSM 20069)<br>GCF_002441765.1 | 0.002<br>(2.32 Mb) | 2,237 | 93,651 | 18,490 | 68,763 |
| *Deinococcus radiodurans* (DSM 20539)<br>GCF_020546685.1 | 0.003<br>(3.28 Mb) | 3,124 | 95,977 | 31,440 | 74,144 |
| *Sphingobacterium lactis* (DSM 22361)<br>GCF_900107985.1 | 0.004<br>(4.00 Mb) | 3,409 | 95,659 | 35,425 | 74,442 |
| *Aeromonas hydrophila* (DSM 30187)<br>GCF_000014805.1 | 0.005<br>(4.74 Mb) | 4,167 | 97,195 | 35,639 | 74,403 |
| *Cupriavidus necator* (DSM 531)<br>GCF_001598755.1 | 0.007<br>(6.91 Mb) | 6,270 | 99,142 | 39,081 | 76,658 |
| *Citrus sinensis* (orange)<br>GCF_022201045.2 | 0.30 | 23,555 | 6,240,931 | 172,029 | 3,025,652 |
| *Cucumis melo* (melon)<br>GCF_025177605.1 | 0.44 | 20,740 | 7,043,235 | 192,501 | 3,973,864 |
| *Daucus carota* (carrot)<br>GCF_001625215.2 | 0.44 | 33,076 | 4,704,375 | 236,631 | 2,980,967 |
| *Malus domestica* (apple)<br>GCF_042453785.1 | 0.65 | 39,340 | 5,997,781 | 192,952 | 3,048,200 |
| *Solanum lycopersicum* (tomato)<br>GCF_036512215.1 | 0.83 | 28,610 | 6,380,533 | 200,334 | 3,574,046 |
| *Spinacia oleracea* (spinach)<br>GCF_020520425.1 | 0.89 | 28,769 | 4,445,563 | 172,838 | 2,679,401 |
| *Zea mays* (maize)<br>GCF_902167145.1 | 2.18 | 34,308 | 5,712,403 | 223,529 | 3,178,695 |
| *Humulus lupulus* (hop)<br>GCF_963169125.1 | 2.49 | 35,582 | 5,606,004 | 163,718 | 2,929,758 |
| *Hordeum vulgare* (barley)<br>GCF_904849725.1 | 4.23 | 31,447 | 5,004,202 | 187,369 | 2,725,977 |

To test PepLocus with eukaryotic genomes, another dataset of nine crop species from the Proteomes that Feed the World project [13] was selected using the criteria described in our previous study [14, 15] (Table 1). Genome assemblies and their corresponding gene annotations were retrieved from NCBI RefSeq [12]. Raw label-free MS/MS data for each species were obtained from the PRIDE repository under the dataset identifier PXD076526 [16].

Database searches were performed using FragPipe v23.1 [17] against the RefSeq protein sequences of each species. Reversed decoy sequences and common contaminants from the cRAP database [18] were added using Philosopher v5.1.2 [19]. Peptides were identified with MSFragger v4.3 [20] using trypsin/P specificity, fully tryptic peptides of 7-50 residues, up to three missed cleavages and precursor and fragment mass tolerances of 20 ppm. Additional scoring features were computed with MSBooster v1.3.17 [21], using Koina [22] to obtain Prosit predictions of fragment ion intensity (Prosit_2020_intensity_HCD) and retention time (Prosit_2019_irt) [23, 24]. Peptide-spectrum matches (PSMs) were rescored with Percolator v3.7.1 [25], followed by protein inference and filtering with Philosopher at a 1% false discovery rate (FDR) at the PSM, peptide and protein levels. Decoy and contaminant matches were removed.

To obtain peptide sequences independently of the protein databases, raw files were converted to mzML using ThermoRawFileParser v2.0.0 [26], and all MS/MS spectra were de novo sequenced with Casanovo [3] using the casanovo_orbitrap_v5-2-0 model weights, reporting the top-scoring sequence per spectrum. Bacterial and crop spectra were sequenced with Casanovo v5.2.1, a beam size of one, peptide lengths of 6–50 residues and a precursor mass tolerance of 50 ppm. All other settings were default, and all predictions were retained without a score threshold.

For mapping, modification annotations were removed from both peptide sets, sequences were deduplicated per species and peptides shorter than six residues were excluded, leaving peptides of 7–50 residues for FragPipe and 6–49 residues for Casanovo.

RNA-seq reads for the nine crop species were sampled from the NCBI Sequence Read Archive (SRA) using VARUS [27] and aligned to their respective genome assemblies with HISAT2 v2.2.1 [28] without annotated splice sites. The coordinate-sorted alignments provided the splice-junction evidence for peptide mapping.

### 2.4. Runtime, memory and benchmarking

All mapping experiments were performed using PepLocus v1.0.0, which is fully written in Python, with eight threads unless otherwise specified. Mapping coverage was defined as the fraction of input peptides with at least one placement. Overlapping placements of a peptide on the same contig and strand were grouped into one genomic region, and a peptide was considered ambiguous if it mapped to more than one region. Ambiguity and sensitive-mode results refer to runs with the genome assembly alone. Runtimes are wall-clock times of complete runs, including reading the inputs and writing all outputs. Exact mapping denotes complete runs without approximate matching (--exact-only). For Casanovo, mapping outcomes in default mode were related to the Casanovo score, using for each sequence the highest score among its PSMs. To estimate chance placements, the Casanovo sequences of at least nine residues without an exact match in the genome-only default run (all for bacteria and a random sample of 200,000 per crop) were reversed and mapped with the same settings. The approximate placement rate of these decoys, by length, estimated the number of chance placements among the approximate placements of the original sequences. In addition, bacterial spectra identified by both FragPipe and Casanovo were matched by scan number, and approximate placements of Casanovo sequences that differed from the FragPipe peptide were compared with the exact placements of that peptide (overlap on the same contig and strand). Carrot and barley spectra were matched in the same way, using the spectrum-level results of their FragPipe searches. The mass change of an edit was calculated from the Casanovo and genome residues.

For all runs, total and stage-specific runtimes were recorded, and peak memory usage was measured using the proportional set size (PSS). Computational scaling was evaluated using the carrot genome by measuring runtime and memory usage across varying peptide counts (nested random subsets of 10,000-100,000 FragPipe peptides and 10,000-1,000,000 Casanovo sequences, as well as the complete peptide lists) and thread counts (1-16).

We compared the exact search of PepLocus with three tools for mapping peptides to translated genomes. SeqKit v2.14.0 [29] served as an exact-matching baseline using six-frame translation followed by seqkit locate with its FM-index option (-F). We also tested TBLASTN (BLAST+ v2.16.0) [30] and MMseqs2 v20 [31] in translated search mode.

For TBLASTN, we used settings suitable for short queries, with the PAM30 substitution matrix, a word size of two and a maximum of 100,000 target sequences. We disabled low-complexity filtering and composition-based statistics. For MMseqs2, we searched open reading frames of at least six codons, set the sensitivity to 7.5 and the k-mer length to five, disabled masking and composition-bias correction. Both tools used an E-value threshold of 10□. All tools used the genetic code appropriate for each genome and ran with eight threads, and runtime included index construction.

We used the complete peptide lists for *Lactococcus cremoris* (18,490 FragPipe peptides and 68,763 Casanovo sequences) and randomly selected 10,000 sequences from each list for orange (*Citrus sinensis*). TBLASTN was run only on the *L. cremoris* lists because of its long runtime on the larger orange genome. We ran PepLocus with --exact-only and used its exact contiguous placements as the reference for calculating recall. A placement reported by another tool was considered exact if the alignment covered the entire peptide and both sequences were identical after replacing isoleucine with leucine. Finally, protein mapping was compared with ProteoMapper v1.7 [32] on the complete Casanovo lists and RefSeq proteins of the nine crops, with eight threads for both tools and the indexing of the protein database included in the ProteoMapper runtime.

## 3. Results and Discussion

PepLocus is a standalone command-line tool that uses the Aho-Corasick algorithm [10] to search millions of peptides against six-frame genomic translations. Beyond exact matching, PepLocus supports splice-aware mapping, approximate matching with single amino acid edits or adjacent swaps, and uncertainty-aware mapping of low-confidence residues (Figure 1a).

**Figure 1.**
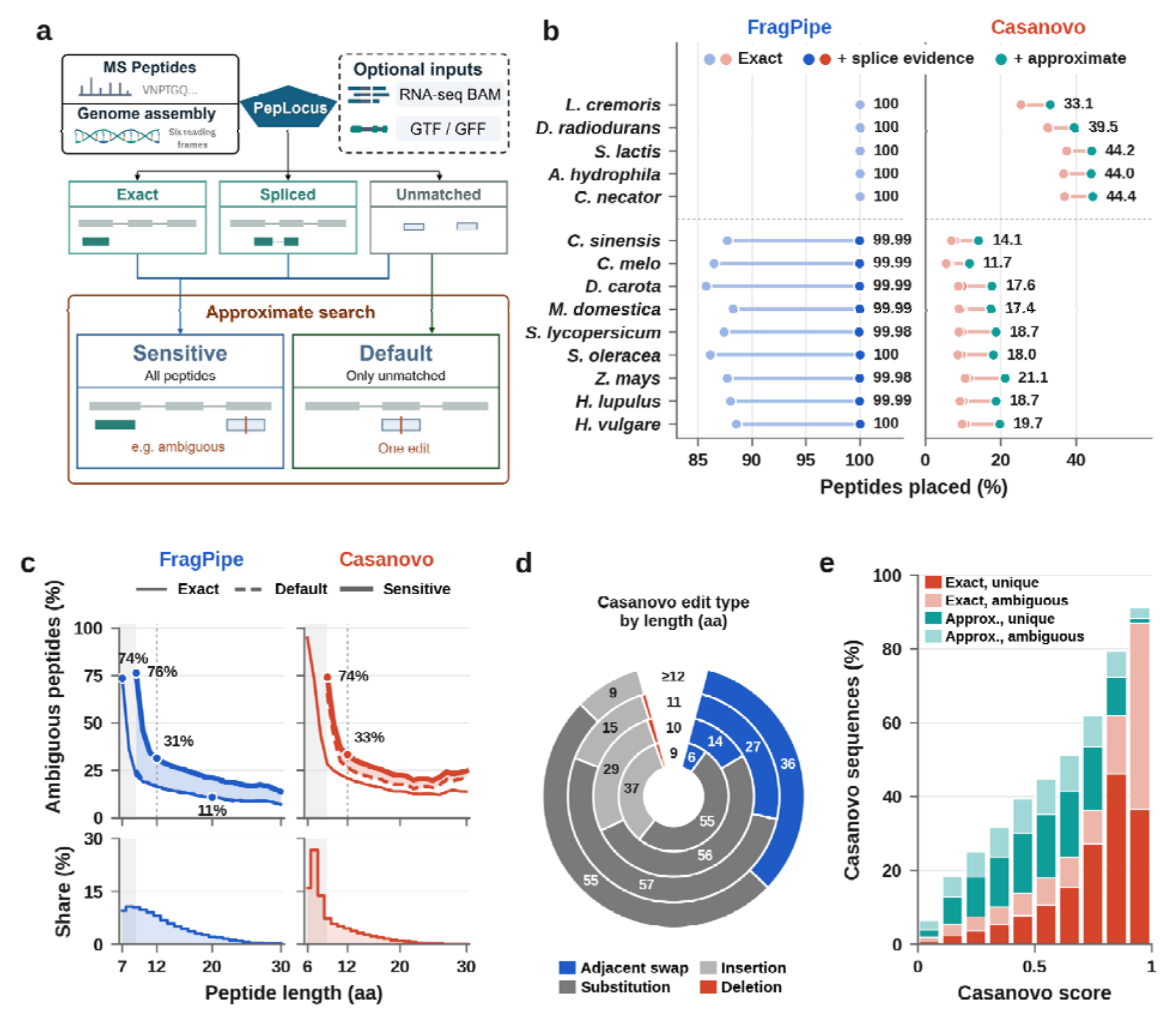
Peptide mapping and localization ambiguity across five bacterial and nine crop genomes. (a) Overview of PepLocus. Peptides are searched in all six reading frames, and gene annotations or RNA-seq alignments can supply splice junctions. Default mode searches for approximate matches only for unmatched peptides, whereas sensitive mode searches all peptides. A peptide is ambiguous if it maps to more than one region. (b) Proportion of peptides placed in each genome by exact matching with the assembly alone (light), after adding splice evidence (dark, crops only) and after approximate matching (teal). FragPipe peptides are blue and Casanovo sequences red. (c) Localization ambiguity by peptide length for exact matches and for all matches in default and sensitive mode (top), and length distribution of exactly mapped peptides (bottom), pooled across crops. (d) Edit types among Casanovo sequences approximately mapped to a single region, by peptide length from nine (inner ring) to 12 or more residues (outer ring). Numbers give the percentages of substitutions, adjacent swaps and insertions (n = 1,190,889). An insertion is an additional amino acid in the peptide relative to the genome. (e) Mapping of Casanovo sequences by highest Casanovo PSM score: proportion mapped exactly or approximately to one or more regions per score interval of 0.1. Panels (d) and (e) show pooled crop results in default mode.

PepLocus takes a genome assembly in FASTA format and a peptide list as plain text, FASTA, TSV or mzTab (e.g., Casanovo output), and optionally a GTF/GFF annotation and RNA-seq alignments in BAM format, which require no index. PepLocus reports all placements of each peptide rather than a single best match. Placements are written in BED12 format for genome browsers, with exact and approximate placements in separate files and an additional track of tryptic-compatible placements. A placement table gives the genomic translation, splice evidence and, for approximate placements, the edit. Further files list the regions per peptide, unmapped peptides and a run summary.

To evaluate PepLocus on genomes of increasing size and complexity and on peptides from different identification strategies, we applied it to five bacterial assemblies of 2.3 to 6.9 Mb and nine crop assemblies of 0.3 to 4.2 Gb (Table 1). Each genome was paired with database-derived peptides identified with FragPipe and de novo sequences from Casanovo. Casanovo sequences were not filtered by score, to test PepLocus at full scale and to relate mapping outcomes to the score, giving 68,763 to 76,658 sequences per bacterial strain and 2.7 to 4.0 million per crop, many of which were expected to contain incorrectly assigned residues.

### 3.1. Exact and splice-aware mapping

Exact matches provide the most direct link between a peptide and its genomic origin. A match counted as exact if the peptide was identical to the translated genome sequence, with isoleucine and leucine treated as equal. We therefore searched for such matches first, beginning with the bacterial genomes. Because the bacterial FragPipe searches used protein sequences translated from each assembly, all 160,075 FragPipe peptides were placed, as expected (Figure 1b). In contrast, only 33.9% of the 368,410 Casanovo sequences were placed (25.3-37.5% per strain), because a single incorrectly identified residue is enough to rule out an exact match.

We then turned to the larger crop genomes, in which coding sequences are often interrupted by introns. Here, FragPipe had searched the RefSeq proteins of each species, so its peptides served as a positive control. With the genome assembly alone, PepLocus placed 87.3% of them exactly (85.7-88.5% per crop, Figure 1b), and most of the remaining peptides were expected to span exon junctions. To recover such peptides, PepLocus reconstructs spliced sequences from junctions in gene annotations, RNA-seq alignments or both. Junctions from the RefSeq annotations placed 221,090 (99.8%) of the 221,571 peptides without a contiguous match, raising exact mapping coverage from 87.3% to 99.97% overall and to at least 99.91% in each crop (Figure 1b). Junctions inferred from RNA-seq alignments alone gave 99.72% coverage, so RNA-seq data can largely replace gene annotations as a source of splice junctions. Combining both sources recovered just one more peptide than annotations alone.

We traced the 481 remaining FragPipe peptides that lacked a match back to their reference proteins. None were decoys or contaminants. Each occurred in its reference protein but differed from the translation of the annotated CDS. RefSeq proteins can differ from the assembly when curators use transcript evidence or correct apparent assembly errors [12]. Of the 481 peptides, 459 came from curated RefSeq proteins derived from mRNA (NP_ accessions), 12 from maize mitochondrial proteins affected by RNA editing and 10 from gene models whose protein sequence differed from the translated CDS.

The Casanovo sequences, in contrast, were identified independently of the RefSeq proteins. In the crops, only 8.5% of them were placed exactly with the genome assembly alone, compared with 33.9% in bacteria. Their mapping depended strongly on length: 95% of six-residue sequences but only 4.1% of sequences with at least nine residues were placed exactly, reflecting the higher probability of chance matches for short peptides in large genomes. Splice evidence raised their exact coverage only from 8.5% to 9.1% (Figure 1b), so missing splice junctions explained few of the Casanovo sequences without an exact match.

### 3.2. Approximate matching and localization ambiguity

Exact matching misses peptides that differ from their genomic origin by even a single residue. Such differences can arise from biological variation, genome assembly errors or errors in peptide identification, which are expected to be common among unfiltered de novo sequences [4]. PepLocus supports approximate matching for peptides of at least nine residues, combining a one-edit search, which allows a single amino acid substitution, insertion or deletion, with an adjacent-swap search (Methods). Adjacent swaps are relevant for de novo sequences because they preserve the precursor mass [4]. Because exact placements are the most reliable and approximate matching is more demanding, PepLocus applies approximate matching only to peptides without an exact match in its default mode.

In bacteria, all FragPipe peptides had already been placed exactly, whereas approximate matching raised Casanovo coverage from 33.9% to 41.2% (33.1-44.4% per strain, Figure 1b). In the crops, approximate matching placed 364 of the 481 FragPipe peptides that lacked an exact match even with RefSeq splice junctions, raising FragPipe coverage to 99.99% (99.98-100% per crop). Each of these 364 peptides differed from the assembly by a single edit. The remaining 117 were shorter than nine residues or differed by more than one edit. For the crop Casanovo sequences, approximate matching with the genome assembly alone increased coverage from 8.5% to 16.7%. With splice evidence added, coverage reached 11.7-21.1% per crop (Figure 1b). To estimate how many approximate placements arose by chance, we mapped the reversed sequences as decoys (Methods). Decoys indicated that 1.0-2.4% of the approximate Casanovo placements in bacteria but 34-59% in the crops could be expected by chance, mostly for nine- and ten-residue sequences. Spectra identified by both FragPipe and Casanovo in bacteria provided a further test. Of 18,072 Casanovo sequences that differed from the FragPipe peptide and were placed only approximately, 67% mapped to the FragPipe peptide’s locus, reflecting de novo errors. Of the rest, 95% overlapped another, mostly co-eluting FragPipe peptide, suggesting co-isolation rather than chance. Carrot and barley spectra supported the decoy estimates (Supplementary File 1).

A peptide that maps to more than one genomic region, which we call ambiguous, cannot be assigned to a single locus from its sequence alone. Localization ambiguity was rare in bacteria but common in the crops, which have larger genomes and more duplicated genes. In bacteria, 1.0% of mapped FragPipe peptides and 2.1% of mapped Casanovo sequences were ambiguous (at most 2.0% and 3.7% in any strain). In the crops, 23.6% and 49.4% were. The proportion was lowest in melon (15.0%) for FragPipe and in orange (34.7%) for Casanovo, and highest in apple for both (43.8% and 59.8%).

In the crops, Casanovo sequences were ambiguous more often than FragPipe peptides, mainly because they were shorter (Figure 1c). Among exact matches, ambiguity fell steeply with length, as short peptides often match several positions by chance: 74% of seven-residue FragPipe peptides were ambiguous, compared with 22% at nine residues and 11% at 20. Most exactly mapped Casanovo sequences had 6-8 residues (57%, compared with 20% of FragPipe peptides), but at equal length the difference was much smaller: at 9-12 residues, 24.6% of Casanovo sequences and 19.0% of FragPipe peptides were ambiguous. Approximate matches showed the same effect: 58% of approximately mapped Casanovo sequences had only nine or ten residues, and 49% were ambiguous. Short peptides therefore require caution when assigned to a specific locus.

Even a longer peptide that maps exactly to a single region is not necessarily correctly localized. Closely related regions, for example within gene families, may differ from it by only one edit or adjacent swap. If the peptide contains an identification error, which is common in de novo sequences, such a region may be its true origin, so an exact match alone does not prove the sequence correct. To reveal such alternatives, PepLocus offers a sensitive mode, which applies approximate matching to all peptides of at least nine residues rather than only to those without an exact match (default mode). It does not change which peptides are mapped. It only adds approximate placements, which can make an apparently unique peptide ambiguous. Users can then check these candidates against the spectral evidence.

In bacteria, sensitive mode had little effect. It added at least one region to 2,144 mapped FragPipe peptides (1.3%) and 1,588 Casanovo sequences (1.0%), of which 2,033 and 1,493 had previously mapped to a single region, raising ambiguity from 1.0% to 2.3% for FragPipe and from 2.1% to 3.1% for Casanovo.

In the crops, the effect was much larger, especially for FragPipe peptides. Sensitive mode added at least one region to 333,328 exactly placed FragPipe peptides, 245,312 of which (15.7% of all mapped FragPipe peptides) had previously mapped to a single region and thus became ambiguous. Ambiguity rose from 23.6% to 39.3% overall and reached 67.1% in apple. For Casanovo, sensitive mode added at least one region to 345,442 sequences, 232,752 of which (4.9% of all mapped Casanovo sequences) had previously mapped to a single region. Ambiguity rose only from 49.4% to 54.3%, because most exact Casanovo matches were shorter than nine residues and therefore not eligible for approximate matching.

The effect of sensitive mode depended strongly on peptide length (Figure 1c). For nine-residue FragPipe peptides, it raised ambiguity from 24.9% in default mode to 76.4%, but at 20 residues only from 10.8% to 21.0%. In sensitive mode, ambiguity fell sharply between nine and 12 residues, from 76.4% to 31.4% for FragPipe and from 74.2% to 33.3% for Casanovo, and by less than three percentage points per additional residue beyond 12. Sensitive mode may therefore be most informative for peptides of at least 12 residues, where a close alternative match is less likely to arise by chance and can point to a related gene or a recent duplication. The cutoffs of nine and 12 residues used for approximate matching were chosen because ambiguity fell steeply up to these lengths, for exact matches and in sensitive mode, respectively, and only slowly beyond them. Decoys supported these cutoffs: in the crops, 57% of nine-residue decoys but only 0.5% of 12-residue decoys were placed approximately, compared with 4.3% and 0%, respectively of peptide length, in bacteria. Isobaric and near-isobaric edits (adjacent swaps, K/Q substitutions) were more reliable: 26% of crop sequences with one were expected by chance, compared with 60% otherwise. For large genomes, approximate placements of sequences shorter than 12 residues should therefore be treated with caution. When approximate placements make a peptide ambiguous, the competing sequences can be checked against the spectrum for fragment ions that support or exclude the residues in which they differ. Tools such as the Universal Spectrum Explorer [33] allow such sequence hypotheses to be compared, including against fragment intensities predicted by Prosit [23].

Approximate placements also show how Casanovo sequences differ from the genome. Among the 1,190,889 crop Casanovo sequences that lacked an exact match but mapped approximately to a single region (Figure 1d), substitutions accounted for 55.4% of edits, adjacent swaps for 24.5%, insertions for 19.3% and deletions for the remainder. Adjacent swaps, which decoys rarely produced (2%), made up 36% of edits at 12 or more residues, consistent with residue-order errors in de novo peptide identification [4]. Nine-residue sequences showed many insertions (37%), as did decoys (43%).

Higher-scoring Casanovo sequences were more likely to map to the crop genomes (Figure 1e). Of the 4.9% with a score of at least 0.8, 68% mapped exactly and 14% approximately; of those scoring below 0.5, only 13% mapped, 70% of them only approximately. Filtering by score before approximate matching could therefore shorten the search while removing mainly low-confidence matches. Uncertainty-aware mapping, which matches residues with low Casanovo scores by mass, placed a further 3,298 of 1.5 million eligible carrot sequences (0.2%) in 7.4 min (Supplementary File 1).

### 3.3. Runtime, memory usage and comparison with other mapping tools

To test how PepLocus scales with millions of peptides and large genomes, we recorded the runtime and peak memory use of all mapping runs, which used eight threads unless otherwise specified. The bacterial genomes were mapped within seconds: complete runs took 4-14 s in default mode and 16-40 s in sensitive mode. For the crops, mapping each full FragPipe list to the assembly alone took 1.9-23 min in default mode (median 4.5 min) and 13-161 min in sensitive mode (median 31 min, Figure 2a). Approximate matching accounted for 78% of the search time in default mode, whereas the exact search step took a median of only 45 s per crop.

**Figure 2.**
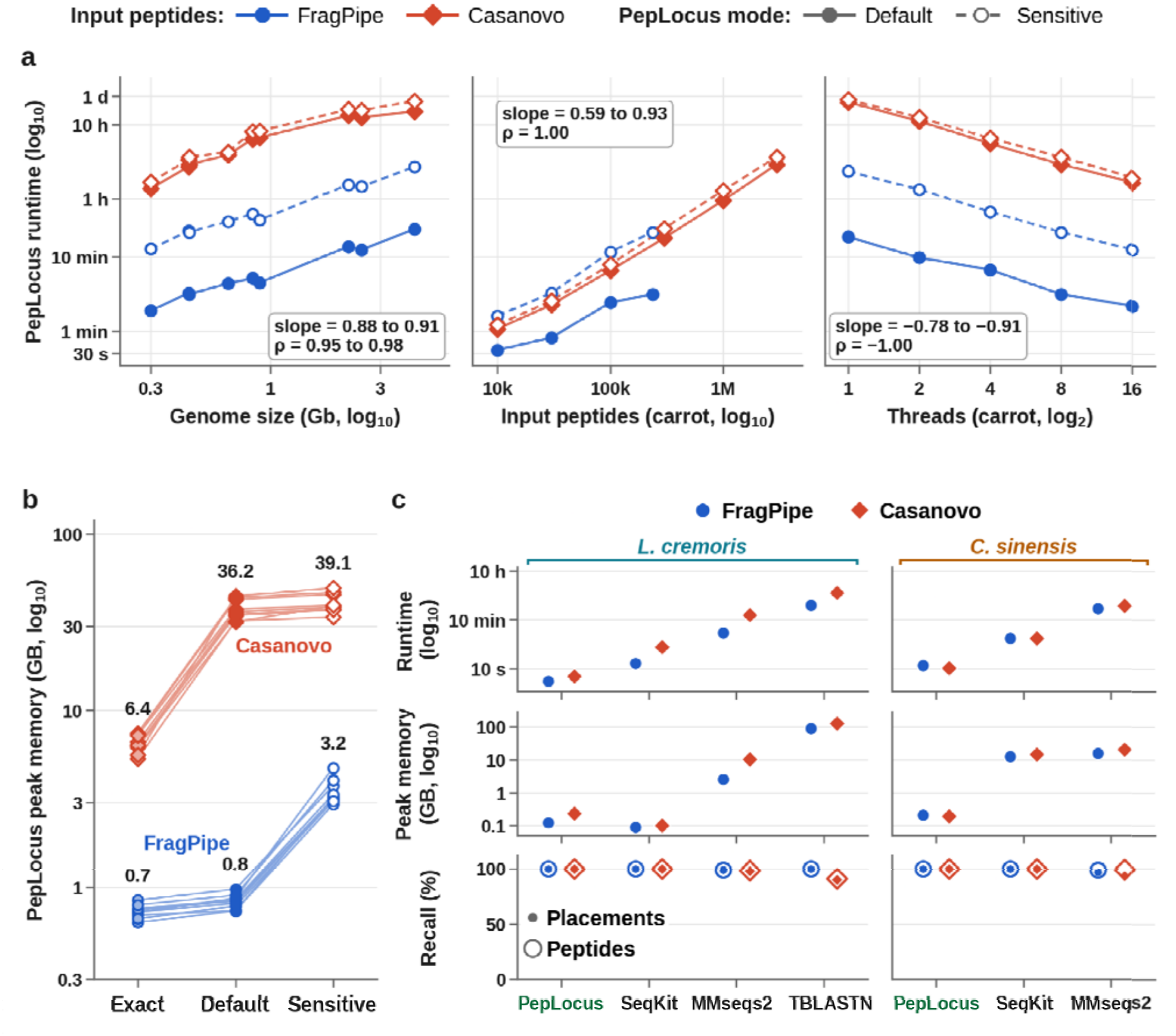
Runtime, memory and comparison with other tools. (a) Runtime of PepLocus on the nine crop genomes versus genome size, number of input peptides for carrot (nested random subsets of 10,000 to 1,000,000 peptides and the complete lists) and number of threads for the complete carrot lists. ρ gives the Spearman correlation and slope of a least-squares line on the logarithmic axes, each as a range where settings differ. (b) Peak memory during the exact search (Exact) and complete runs in default and sensitive mode. Lines connect the values of one crop genome, and numbers give the median. (c) Comparison of the PepLocus exact search with tools that search peptides against the translated genome, for the complete *L. cremoris* lists and 10,000-peptide random subsets for *C. sinensis* (orange), with eight threads: runtime including index construction, peak memory and recall of the exact placements (small filled symbols) and of the peptides with at least one exact placement (large open symbols) reported by PepLocus. TBLASTN was not run on the *C. sinensis* subsets.

Mapping each crop’s Casanovo list of roughly three million sequences took 1.4-15.0 h in default mode and 1.7-20.7 h in sensitive mode. The exact search step took a median of 7.7 min per crop, but approximate matching accounted for 98% of the search time, as most sequences required it (87% in default and 90% in sensitive mode).

For both crop peptide sets, runtime correlated strongly with genome size and scaled almost proportionally with it (Spearman ρ = 0.95-0.98, mean log-log slope 0.90, Figure 2a). With eight threads, PepLocus in default mode processed a median of 543 FragPipe and 145 Casanovo peptides × Gb per second. On the carrot genome, a tenfold increase in the number of FragPipe peptides increased runtime by a factor of 3.9 in default mode and 7.0 in sensitive mode, and by 8.0-8.6-fold for Casanovo. Reducing the Casanovo list from 3.0 million sequences to one million shortened runtime from about 3 h to less than 1 h. Increasing the thread count from 1 to 16 sped up FragPipe mapping by a factor of 8.5 in default mode and 11.2 in sensitive mode, and Casanovo mapping by factors of 11.9 and 11.1 (mean log-log slope −0.86, Figure 2a).

Splice evidence increased the median runtime of exact mapping for crop FragPipe peptides from 1.7 min with the assembly alone to 2.9 min with gene annotations and 6.1 min with annotations and RNA-seq alignments, and for Casanovo sequences from 20.5 to 26.2 and 29.7 min, respectively. Peak memory stayed below 1.1 GB and 7.7 GB, respectively.

Peak memory use was low for exact mapping and driven mainly by approximate matching. Bacterial runs used at most 0.7 GB in default mode and 1.1 GB in sensitive mode. In the crops, exact mapping with the assembly alone required 0.6-0.8 GB for FragPipe peptides and 5.4-7.5 GB for Casanovo sequences (Figure 2b), whereas complete runs required 0.7-1.0 GB (default) and 2.9-4.7 GB (sensitive) for FragPipe and 32-50 GB for Casanovo. Peak memory therefore correlated more strongly with the number of peptides searched approximately (Spearman ρ = 0.90) than with genome size. For carrot, reducing the Casanovo list from 3.0 million sequences to one million cut peak memory use from 35 to 13 GB. As peptides are searched independently, large lists can be split to limit memory or to distribute the search across machines.

To test whether the exact search finds all genomic placements and how fast it is, we benchmarked PepLocus against SeqKit, an exhaustive exact-matching baseline, and the translated similarity searches TBLASTN and MMseqs2 (Figure 2c). We used the complete FragPipe and Casanovo lists of *L. cremoris* and 10,000 peptides from each orange list, and calculated peptide and placement recall as the percentage of peptides and genomic placements found by PepLocus that each tool also recovered. SeqKit and PepLocus reported identical placements for all four lists, confirming that the exact search was complete. PepLocus took 4-13 s, compared with 16-129 s for SeqKit with its FM index (75-5,274 s without it), a speedup of 4-12-fold (21-502-fold without it), and PepLocus used less than 0.3 GB of memory, compared with up to 14 GB for the FM index of SeqKit.

For *L. cremoris*, TBLASTN recovered all FragPipe peptides and 99.8% of their placements, but only 91.1% of the Casanovo sequences and 90.1% of their placements. All 1,554 missed Casanovo sequences match the genome only when isoleucine and leucine are treated as equal: Casanovo reported leucine where the genome encodes isoleucine, and TBLASTN, unlike PepLocus, treats the two as different. FragPipe peptides were unaffected because they were identified from the translated genome itself. TBLASTN took 2,081 s for FragPipe and 5,869 s for Casanovo, with peak memory of 92 and 127 GB, respectively. We did not run it on the orange subsets: 100 FragPipe peptides took 3.8 h and produced 8.0 million hits, so 10,000 peptides would have taken an estimated 16 days.

MMseqs2 found almost all peptides but missed some of their placements. Across the four lists, it recovered 98.5-99.4% of peptides and 93.4-98.5% of placements, with runtimes of 206-1,943 s (57-185 times longer than PepLocus) and peak memory of 2.5-20.4 GB. The gap was largest for the orange Casanovo sequences, which had an average of ten placements each: MMseqs2 recovered 99.4% of these sequences but only 93.4% of their placements. In proteogenomics, a tool that misses placements can make an ambiguous peptide look unique and wrongly support one gene model.

When peptides need to be linked to existing gene models, PepLocus can search its peptide index against a protein database (Methods). Mapping the full Casanovo lists to the nine crop RefSeq proteomes, PepLocus and ProteoMapper gave identical results, placing the same 1,673,023 sequences (6.0%) at the same 3,919,214 protein positions. PepLocus needed a median of 58 s and 5.4 GB of memory per crop, compared with 15.0 min and 16.9 GB for ProteoMapper, a median speedup of 13.8-fold across crops. We therefore replaced ProteoMapper with PepLocus in GAP-MS [15].

## 4. Conclusions

PepLocus maps peptide sequences directly to genome assemblies, independent of existing gene models and peptide identification workflows. By combining six-frame sequence matching with splice-aware and uncertainty-aware mapping, it extends the genomic interpretation of peptide evidence beyond conventional approaches based on reference proteomes. Across five bacterial and nine crop genomes, it placed all database-derived peptides in bacteria and nearly all in crops once splice junctions were supplied, and junctions from RNA-seq alignments alone were almost as effective as gene annotations.

Beyond exact matching, PepLocus accommodates single amino acid substitutions, insertions, deletions and adjacent swaps, which may arise from biological variation or peptide identification errors. Its sensitive mode reveals alternative genomic regions that exact matching alone overlooks, giving a more complete assessment of localization ambiguity. Approximate placements, however, are candidate origins that often arise by chance for sequences shorter than 12 residues in large genomes, and should not be read as confirmed peptide corrections without further validation.

PepLocus matched an exhaustive search while running 4-12 times faster and recovered all placements that similarity-based tools partly missed, making genome-wide mapping practical even for millions of unfiltered de novo sequences. It can thus support the refinement of gene annotations, the investigation of genome-protein discrepancies and the search for unannotated coding regions, particularly in non-model organisms.

## 5. Software availability

PepLocus is distributed through PyPI under the MIT license, with source code and documentation at https://github.com/wilhelm-lab/PepLocus.

## 6. Supplementary data

Supplementary File 1 is available online. All genome assemblies, peptide lists and PepLocus outputs have been deposited in Zenodo (https://doi.org/10.5281/zenodo.25428198).

## 8. Acknowledgements

The authors thank all members of the WilhelmLab, the international “Proteomes that Feed the World” program, and Prof. Dimitri Frishman for their fruitful discussions and valuable scientific input.

## References

1. Nesvizhskii, A.I., Proteogenomics: concepts, applications and computational strategies. Nat Methods, 2014. 11(11): p. 1114–25.

2. Ruggles, K.V., et al., Methods, Tools and Current Perspectives in Proteogenomics. Mol Cell Proteomics, 2017. 16(6): p. 959–981.

3. Yilmaz, M., et al., Sequence-to-sequence translation from mass spectra to peptides with a transformer model. Nat Commun, 2024. 15(1): p. 6427.

4. van Puyenbroeck, S., et al., Limitations of de novo peptide sequencing in resolving sequence ambiguity. Nat Methods, 2026.

5. Ferro, M., et al., PepLine: a software pipeline for high-throughput direct mapping of tandem mass spectrometry data on genomic sequences. J Proteome Res, 2008. 7(5): p. 1873–83.

6. Guillot, L., et al., Peptimapper: proteogenomics workflow for the expert annotation of eukaryotic genomes. BMC Genomics, 2019. 20(1): p. 56.

7. Sanders, W.S., et al., The proteogenomic mapping tool. BMC Bioinformatics, 2011. 12: p. 115.

8. Schlaffner, C.N., et al., Fast, Quantitative and Variant Enabled Mapping of Peptides to Genomes. Cell Syst, 2017. 5(2): p. 152–156.e4.

9. Askenazi, M., K.V. Ruggles, and D. Fenyo, PGx: Putting Peptides to BED. J Proteome Res, 2016. 15(3): p. 795–9.

10. Aho, A.V. and M.J. Corasick, Efficient string matching: an aid to bibliographic search. Commun. ACM, 1975. 18(6): p. 333–340.

11. Abele, M., et al., Proteomic Diversity in Bacteria: Insights and Implications for Bacterial Identification. Molecular & Cellular Proteomics, 2025. 24(3).

12. Goldfarb, T., et al., NCBI RefSeq: reference sequence standards through 25 years of curation and annotation. Nucleic Acids Res, 2025. 53(D1): p. D243–d257.

13. The Proteomes that Feed the World. Available from: https://www.ls.tum.de/crop-proteomes/the-proteomes-that-feed-the-world/.

14. Abbas, Q., et al., Exploring crop genomes: assembly features, gene prediction accuracy, and implications for proteomics studies. BMC Genomics, 2024. 25(1): p. 619.

15. Abbas, Q., et al., GAP-MS: Automated validation of gene predictions using integrated mass spectrometry evidence. bioRxiv, 2026: p. 2026.03.17.712294.

16. Perez-Riverol, Y., et al., The PRIDE database at 20 years: 2025 update. Nucleic Acids Res, 2025. 53(D1): p. D543–d553.

17. Yu, F., et al., Analysis of DIA proteomics data using MSFragger-DIA and FragPipe computational platform. Nature Communications, 2023. 14(1): p. 4154.

18. The common Repository of Adventitious Proteins, cRAP. Available from: https://www.thegpm.org/crap/.

19. da Veiga Leprevost, F., et al., Philosopher: a versatile toolkit for shotgun proteomics data analysis. Nature Methods, 2020. 17(9): p. 869–870.

20. Kong, A.T., et al., MSFragger: ultrafast and comprehensive peptide identification in mass spectrometry–based proteomics. Nature Methods, 2017. 14(5): p. 513–520.

21. Yang, K.L., et al., MSBooster: improving peptide identification rates using deep learning-based features. Nat Commun, 2023. 14(1): p. 4539.

22. Lautenbacher, L., et al., Koina: Democratizing machine learning for proteomics research. Nat Commun, 2025. 16(1): p. 9933.

23. Gessulat, S., et al., Prosit: proteome-wide prediction of peptide tandem mass spectra by deep learning. Nature Methods, 2019. 16(6): p. 509–518.

24. Wilhelm, M., et al., Deep learning boosts sensitivity of mass spectrometry-based immunopeptidomics. Nature Communications, 2021. 12(1): p. 3346.

25. The, M., et al., Fast and Accurate Protein False Discovery Rates on Large-Scale Proteomics Data Sets with Percolator 3.0. Journal of the American Society for Mass Spectrometry, 2016. 27(11): p. 1719–1727.

26. Hulstaert, N., et al., ThermoRawFileParser: Modular, Scalable, and Cross-Platform RAW File Conversion. Journal of Proteome Research, 2020. 19(1): p. 537–542.

27. Stanke, M., et al., VARUS: sampling complementary RNA reads from the sequence read archive. BMC Bioinformatics, 2019. 20(1): p. 558.

28. Kim, D., et al., Graph-based genome alignment and genotyping with HISAT2 and HISAT-genotype. Nat Biotechnol, 2019. 37(8): p. 907–915.

29. Shen, W., et al., SeqKit: A Cross-Platform and Ultrafast Toolkit for FASTA/Q File Manipulation. PLoS One, 2016. 11(10): p. e0163962.

30. Camacho, C., et al., BLAST+: architecture and applications. BMC Bioinformatics, 2009. 10: p. 421.

31. Steinegger, M. and J. Söding, MMseqs2 enables sensitive protein sequence searching for the analysis of massive data sets. Nature Biotechnology, 2017. 35(11): p. 1026–1028.

32. Mendoza, L., et al., Flexible and Fast Mapping of Peptides to a Proteome with ProteoMapper. J Proteome Res, 2018. 17(12): p. 4337–4344.

33. Schmidt, T., et al., Universal Spectrum Explorer: A Standalone (Web-)Application for Cross-Resource Spectrum Comparison. J Proteome Res, 2021. 20(6): p. 3388–3394.

