## Supplementary File 1 for "PepLocus: direct, splice-aware, and error-tolerant peptide-to-genome mapping at scale"

**PepLocus: direct, splice-aware, and error-tolerant peptide-to-genome mapping at scale**

*Qussai Abbas, Ayla Schröder, Mathias Wilhelm*

This file covers two optional search modes not used in the main evaluation, junction discovery (S.1) and uncertainty-aware mapping (S.2). It also estimates how many approximate placements arise by chance (S.3) and shows a use case, clusters of Casanovo sequences outside annotated crop genes (S.4).

### S.1. Junction discovery

When annotations or RNA-seq data are incomplete, an optional mode searches for new splice junctions. For unmapped peptides of at least 11 residues (so that at least three residues besides the two anchors confirm the junction), it anchors exact matches of at least four residues at each end, joins them across a single intron of 20–10,000 bp with canonical splice sites (GT-AG, GC-AG or AT-AC), and checks that the spliced sequence translates back to the peptide. Discovered placements are labelled “novel” and need independent validation. Discovery stops recording an anchor after 2,000 occurrences per contig and strand, and stops testing a peptide after 10,000 candidate junctions per contig and strand. Peptides affected by either limit are reported as search-limited.

Without any splice evidence, discovery placed 84,620 crop FragPipe peptides, compared with 221,090 with RefSeq junctions (Tables S1 and S2). It took 0.3–2.6 h per crop for FragPipe peptides but 17–88 h for unfiltered Casanovo sequences, and the maize run had not finished after seven days, so discovery suits database-derived or score-filtered peptide lists.

Of the 221,090 peptides placed through annotated junctions, 19.0% were shorter than 11 residues and 30.2% had the junction within three residues of an end, too close for an anchor (Table S2). Discovery placed 76.8% of the remaining eligible peptides. Its placements agreed with the annotation. Only 3 of the 84,620 peptides lacked an annotation-supported placement, and 93.9% of placements matched an annotated junction.

**Table S1.** Junction discovery with the genome assembly alone. Searched peptides are FragPipe peptides of at least 11 residues without a contiguous placement. Runtimes are with eight threads.

| **Species** | **FragPipe unplaced peptides** | **Placed by discovery** | **Search-limited** | **FragPipe runtime (h)** | **Casanovo runtime (h)** |
| --- | --- | --- | --- | --- | --- |
| *Citrus sinensis* (orange) | 16,659 | 9,569 | 3,159 | 0.27 | 16.6 |
| *Cucumis melo* (melon) | 21,153 | 12,377 | 3,364 | 0.57 | 74.7 |
| *Daucus carota* (carrot) | 28,435 | 16,109 | 6,999 | 0.57 | 18.4 |
| *Malus domestica* (apple) | 17,701 | 10,186 | 3,520 | 0.31 | 34.4 |
| *Solanum lycopersicum* (tomato) | 20,581 | 10,473 | 9,400 | 0.39 | 41.1 |
| *Spinacia oleracea* (spinach) | 19,746 | 8,507 | 12,290 | 0.40 | 41.4 |
| *Zea mays* (maize) | 22,440 | 7,974 | 19,115 | 2.55 | >7 days |
| *Humulus lupulus* (hop) | 15,503 | 6,039 | 12,641 | 1.63 | 87.5 |
| *Hordeum vulgare* (barley) | 17,178 | 3,386 | 16,498 | 0.87 | 79.2 |

**Table S2.** Crop FragPipe peptides placed only through annotated junctions, by whether discovery could place them. Classes are exclusive and applied from left to right. Other: two or more introns, an intron longer than 10 kb or a non-canonical splice site. Eligible: placed by discovery or search-limited.

| **Species** | **Placed through annotation** | **Shorter than 11 residues** | **Junction ≤3 residues from an end** | **Other** | **Eligible** | **Placed by discovery** | **Search-limited** |
| --- | --- | --- | --- | --- | --- | --- | --- |
| *Citrus sinensis* | 21,070 | 4,458 | 6,255 | 212 | 10,145 | 9,531 | 614 |
| *Cucumis melo* | 26,009 | 4,875 | 7,854 | 314 | 12,966 | 12,323 | 643 |
| *Daucus carota* | 33,747 | 5,317 | 10,131 | 473 | 17,826 | 16,060 | 1,766 |
| *Malus domestica* | 22,624 | 4,989 | 6,848 | 205 | 10,582 | 10,116 | 466 |
| *Solanum lycopersicum* | 25,095 | 4,667 | 7,624 | 270 | 12,534 | 10,406 | 2,128 |
| *Spinacia oleracea* | 23,984 | 4,239 | 7,240 | 329 | 12,176 | 8,464 | 3,712 |
| *Zea mays* | 27,455 | 5,092 | 8,230 | 420 | 13,713 | 7,897 | 5,816 |
| *Humulus lupulus* | 19,644 | 4,148 | 5,981 | 247 | 9,268 | 5,984 | 3,284 |
| *Hordeum vulgare* | 21,462 | 4,284 | 6,614 | 276 | 10,288 | 3,338 | 6,950 |
| **Total** | **221,090** | **42,069** | **66,777** | **2,746** | **109,498** | **84,119** | **25,379** |

### S.2. Uncertainty-aware mapping

PepLocus can also place sequences with low-confidence residues, given per-residue scores, such as those in Casanovo’s mzTab output (below 0.5 counts as uncertain by default), or a list of uncertain positions. Confident residues must match the genome exactly, while each stretch of uncertain residues may be replaced by genome residues of the same total mass (within 0.02 Da), which covers swapped residues and isobaric combinations such as N and GG. A residue counts as uncertain only if it is uncertain in every PSM of the sequence. Only sequences without an exact placement are searched, and they need at least eight confident residues, including a stretch of five. The search also covers supplied splice paths.

In carrot, PepLocus searched 1,513,362 eligible Casanovo sequences and placed 3,298 (0.2%) in 7.4 min (Table S3). In 36.4% of them, the genome had the uncertain residues in a different order, in 44.7% an isobaric combination (such as GG for N) and in 18.8% a near-isobaric one. Approximate matching also placed 31.8% of them.

**Table S3.** Uncertainty-aware mapping of all carrot Casanovo PSMs. Residues with a Casanovo score below 0.5 were treated as uncertain.

|  | **Carrot** |
| --- | --- |
| Casanovo PSMs | 4,704,375 |
| Distinct sequences (at least six residues) | 2,980,967 |
| without uncertain residues | 624,859 |
| fewer than eight confident residues or anchor shorter than five | 755,832 |
| eligible, but with an exact placement | 86,914 |
| searched | 1,513,362 |
| Placed | 3,298 (0.2%) |
| unique | 2,443 |
| ambiguous | 855 |
| Placements | 6,273 |
| Runtime of uncertainty-aware search | 7.4 min |
| Runtime of the whole run | 26.3 min |
| Peak memory | 13.1 GB |

### S.3. Chance placements of approximate matching

Because approximate matching allows one edit, a short sequence can find a near match in a large genome by chance. To estimate how often, we reversed the Casanovo sequences of at least nine residues without an exact match (genome alone, default mode; all sequences for bacteria, 200,000 per crop) and mapped these decoys with the same settings. Decoys keep the length and composition of the originals but should not occur in the genome, so their placement rate per length estimates the chance rate (Table S4). Applied to all eligible sequences, it gives the expected chance placements per genome (Table S5).

In the crops, 57.2% of nine-residue decoys were placed approximately, compared with 63.0% of the original sequences, so about 91% of nine-residue placements can be explained by chance. The decoy rate fell to 0.5% at 12 residues. In bacteria, whose genomes are about 100 times smaller, it was 4.3% at nine residues and at most 0.5% for longer sequences. Overall, 34–59% of approximate placements per crop and 1.0–2.4% per bacterial strain were expected by chance (Table S5). Without them, crop Casanovo coverage would have risen from 8.5% to about 12.4% instead of 16.7%. Decoy placements were mostly substitutions (53%) and insertions (43%) and rarely adjacent swaps (2%), so the frequent swaps in longer Casanovo sequences are unlikely to be chance.

**Table S4.** Approximate placement of Casanovo sequences without an exact match and of their reversed sequences (decoys), by length (genome alone, default mode). Crops: random sample of 200,000 per crop. Bacteria: all eligible sequences. Chance share: decoy rate divided by the rate of the original sequences.

| **Length** | **Crop sequences** | **Placed (%)** | **Decoys placed (%)** | **Chance share (%)** | **Bacterial sequences** | **Placed (%)** | **Decoys placed (%)** | **Chance share (%)** |
| --- | --- | --- | --- | --- | --- | --- | --- | --- |
| 9 | 107,090 | 63.0 | 57.2 | 90.8 | 7,877 | 30.0 | 4.25 | 14.2 |
| 10 | 133,147 | 25.4 | 17.6 | 69.4 | 10,815 | 22.8 | 0.47 | 2.1 |
| 11 | 137,936 | 10.5 | 2.9 | 27.1 | 12,718 | 19.7 | 0.09 | 0.5 |
| 12 | 139,015 | 7.8 | 0.5 | 6.3 | 14,146 | 17.4 | 0.00 | 0.0 |
| 13 | 131,593 | 6.7 | 0.2 | 2.4 | 14,379 | 16.1 | 0.00 | 0.0 |
| 14 | 124,191 | 6.1 | 0.1 | 1.8 | 14,098 | 14.6 | 0.00 | 0.0 |
| 15 | 117,656 | 5.5 | 0.1 | 2.1 | 14,365 | 13.2 | 0.00 | 0.0 |
| ≥16 | 909,372 | 2.7 | 0.1 | 2.9 | 145,615 | 7.4 | 0.00 | 0.0 |

**Table S5.** Expected chance placements among Casanovo sequences placed only approximately (genome alone, default mode): eligible sequences times the decoy placement rate, summed over lengths 9, 10, 11, 12 and ≥13.

| **Species** | **Casanovo sequences** | **Placed only approximately** | **Decoys mapped** | **Expected by chance** | **Chance share (%)** |
| --- | --- | --- | --- | --- | --- |
| *Lactococcus cremoris* | 68,763 | 5,339 | 49,138 | 54 | 1.0 |
| *Deinococcus radiodurans* | 74,144 | 5,318 | 48,376 | 68 | 1.3 |
| *Sphingobacterium lactis* | 74,442 | 4,947 | 44,711 | 56 | 1.1 |
| *Aeromonas hydrophila* | 74,403 | 5,469 | 45,400 | 82 | 1.5 |
| *Cupriavidus necator* | 76,658 | 5,740 | 46,388 | 138 | 2.4 |
| *Citrus sinensis* | 3,025,652 | 199,778 | 200,000 | 67,177 | 33.6 |
| *Cucumis melo* | 3,973,864 | 230,409 | 200,000 | 104,803 | 45.5 |
| *Daucus carota* | 2,980,967 | 246,200 | 200,000 | 119,644 | 48.6 |
| *Malus domestica* | 3,048,200 | 246,392 | 200,000 | 129,635 | 52.6 |
| *Solanum lycopersicum* | 3,574,046 | 332,871 | 200,000 | 190,302 | 57.2 |
| *Spinacia oleracea* | 2,679,401 | 235,843 | 200,000 | 116,967 | 49.6 |
| *Zea mays* | 3,178,695 | 317,826 | 200,000 | 183,182 | 57.6 |
| *Humulus lupulus* | 2,929,758 | 263,219 | 200,000 | 154,237 | 58.6 |
| *Hordeum vulgare* | 2,725,977 | 255,614 | 200,000 | 139,137 | 54.4 |

As a direct test, we matched bacterial spectra identified by both FragPipe (1% FDR) and Casanovo by scan number. Of 295,546 shared spectra, 50.5% gave the same sequence (I and L treated as equal). Of the 18,072 Casanovo sequences that differed and were placed only approximately, 67.2% overlapped the FragPipe peptide’s placement, including 99.0% of those within five edits of it. The 5,935 placed elsewhere were not chance matches either. Of these, 97.6% lay in frame within a protein detected by FragPipe (decoy placements, 25.1%), 94.7% overlapped another FragPipe peptide, and for 65.7% that peptide was identified within 0.5 min of the spectrum (placements at the locus, 3.6%). Only 1.2% of their reversed sequences were placed. These spectra most likely contained a second, co-eluting peptide that Casanovo sequenced instead.

For carrot and barley, we repeated this test with the spectrum-level FragPipe results of all runs. Of 2.6 and 2.7 million shared spectra, 211,152 and 241,934 had a different Casanovo sequence placed only approximately (Table S6). The share placed at the FragPipe locus rose with length, from 21.2% and 14.1% at nine residues to about 60% at 13 or more. Off-locus placements of at least 12 residues again lay mostly in frame within detected proteins (90–94%), but nine-residue ones much less often, closer to decoys. Counting placements at the locus as correct and splitting the rest by how often they fell in detected proteins gave chance shares of 55.8% and 64.8% at nine residues and 2.6% and 4.3% at 12. Decoy estimates were higher up to 11 residues and slightly lower from 12 on, so decoys do not underestimate chance placements of short sequences, and both estimates are low for long ones.

**Table S6.** Shared-spectra test of approximate placements in carrot and barley (all runs, genome alone, default mode), by length, for Casanovo sequences that differed from the FragPipe peptide of the same spectrum. Detected proteins: at least one FragPipe PSM in these runs. Shared-spectra chance share: placements at the FragPipe locus counted as correct, the rest split by their rate in detected proteins, between that of placements at the locus and that of decoys. Decoy chance share: sequences of each length without an exact match times the decoy placement rate.

| **Crop** | **Length** | **Placed approximately** | **At FragPipe locus (%)** | **Off locus, in detected proteins (%)** | **Decoys, in detected proteins (%)** | **Chance share, shared spectra (%)** | **Chance share, decoys (%)** |
| --- | --- | --- | --- | --- | --- | --- | --- |
| Carrot | 9 | 52,004 | 21.2 | 37.1 | 12.4 | 55.8 | 79.3 |
| Carrot | 10 | 33,355 | 37.5 | 53.3 | 6.1 | 28.7 | 42.6 |
| Carrot | 11 | 22,974 | 50.9 | 81.8 | 10.3 | 8.3 | 10.1 |
| Carrot | 12 | 20,017 | 56.1 | 92.7 | 13.0 | 2.6 | 1.7 |
| Carrot | ≥13 | 82,802 | 60.9 | 93.7 | 24.7 | 1.9 | 0.7 |
| Barley | 9 | 66,096 | 14.1 | 28.0 | 5.6 | 64.8 | 87.4 |
| Barley | 10 | 45,482 | 24.6 | 39.4 | 1.5 | 44.3 | 56.6 |
| Barley | 11 | 25,955 | 38.6 | 73.2 | 1.6 | 15.1 | 17.6 |
| Barley | 12 | 20,732 | 46.5 | 90.3 | 6.0 | 4.3 | 3.5 |
| Barley | ≥13 | 83,669 | 59.1 | 93.5 | 7.1 | 1.9 | 1.2 |

Because each approximate placement reports the residues of its edit, its mass change is known. Adjacent swaps are isobaric, K/Q substitutions near-isobaric (0.036 Da, within the precursor tolerance), N/D and Q/E substitutions differ by 0.98 Da (as in deamidation), and other edits by more. Of the crop sequences placed only approximately, 24.0% had an isobaric or near-isobaric edit and 66.6% only other edits, with expected chance shares of 25.9% and 67.1% (Table S7). In the shared spectra of bacteria, carrot and barley, 55–63% of placements at the FragPipe locus had an isobaric or near-isobaric edit, compared with 10–23% of off-locus and 4–14% of decoy placements. Restricting approximate placements to these edits therefore removes most chance placements, at the cost of real placements with other edits.

**Table S7.** Mass change of the edits of Casanovo sequences placed only approximately (genome alone, default mode, at least nine residues). Each sequence is counted once, in the class of its placement with the smallest mass change. Chance share: expected chance placements (from decoy rates by length) divided by observed placements in the class.

| **Mass change** | **Edits** | **Crop sequences (%)** | **Crop chance share (%)** | **Crop chance share, ≥12 residues (%)** | **Bacterial sequences (%)** | **Bacterial chance share (%)** | **Bacterial chance share, ≥12 residues (%)** |
| --- | --- | --- | --- | --- | --- | --- | --- |
| ≤0.04 Da | Adjacent swaps (isobaric), K/Q (near-isobaric) | 24.0 | 25.9 | 0.8 | 36.9 | 0.2 | 0.0 |
| 0.98 Da | N/D, Q/E | 9.4 | 9.1 | 0.2 | 17.5 | 0.0 | 0.0 |
| >0.04 Da, other | All other edits | 66.6 | 67.1 | 6.1 | 45.6 | 3.1 | 0.0 |

### S.4. Use case: Casanovo sequences outside annotated crop genes

FragPipe peptides come from annotated RefSeq proteins and cannot reveal unannotated regions, so for the crops we used Casanovo sequences with a single exact placement (genome alone, default mode). Chance matches are a concern here, as 44% of Casanovo sequences with 6–8 residues mapped outside annotated genes, compared with 0.8% of those with at least 15 residues (FragPipe peptides, 1.1% and 0.01%; Figure S1a). We therefore kept sequences of at least 12 residues with a matching precursor mass and required at least two distinct sequences within 2 kb of each other on the same strand, since several sequences rarely land close together by chance. This gave 497 clusters in the nine crops, 267 with at least three sequences (Table S8).

Three observations independent of the clustering suggest that most clusters are coding regions (Figure S1b). First, 89% of clusters had all sequences in one reading frame, compared with 18% expected for random frames, and 86% had no stop codon in that frame between the first and last sequence. Second, RNA-seq reads covered at least half the span of 71% of clusters, compared with 2.2% of random intergenic windows of the same length on the same contig (five per cluster). Third, spliced reads overlapped 39% of clusters, compared with 1.6% of the random windows. In one maize example, 37 sequences fell into a single open reading frame of 762 codons, 35 kb from the nearest annotated gene and fully covered by RNA-seq reads (Figure S1c). Such clusters may be unannotated genes or exons, but transposable elements, pseudogenes and organellar insertions are also possible, so they are candidates for annotation refinement rather than confirmed genes.

**Table S8.** Clusters of Casanovo sequences outside annotated crop genes. Sequences of at least 12 residues with a matching precursor mass and a single exact placement outside annotated transcripts were chained on the same contig and strand when at most 2 kb apart, with at least two distinct sequences per cluster. One frame: all sequences in one reading frame. No stop codon: none in that frame between the first and last sequence. RNA-seq ≥50%: reads over at least half the cluster span. Spliced: overlapped by reads with an intron.

| **Species** | **Sequences outside genes** | **Clusters** | **≥3 sequences** | **Largest** | **One frame** | **No stop codon** | **RNA-seq ≥50%** | **Spliced** |
| --- | --- | --- | --- | --- | --- | --- | --- | --- |
| *Citrus sinensis* | 345 | 66 | 37 | 30 | 57 | 54 | 41 | 22 |
| *Cucumis melo* | 240 | 52 | 29 | 19 | 50 | 48 | 48 | 30 |
| *Daucus carota* | 339 | 67 | 33 | 10 | 60 | 58 | 42 | 19 |
| *Hordeum vulgare* | 222 | 39 | 14 | 7 | 36 | 36 | 19 | 10 |
| *Humulus lupulus* | 364 | 59 | 39 | 22 | 50 | 49 | 30 | 16 |
| *Malus domestica* | 300 | 48 | 28 | 13 | 41 | 38 | 31 | 22 |
| *Solanum lycopersicum* | 232 | 49 | 22 | 23 | 45 | 44 | 42 | 18 |
| *Spinacia oleracea* | 224 | 49 | 23 | 16 | 48 | 47 | 42 | 18 |
| *Zea mays* | 416 | 68 | 42 | 42 | 57 | 51 | 58 | 38 |
| Total | 2,682 | 497 | 267 | 42 | 444 | 425 | 353 | 193 |

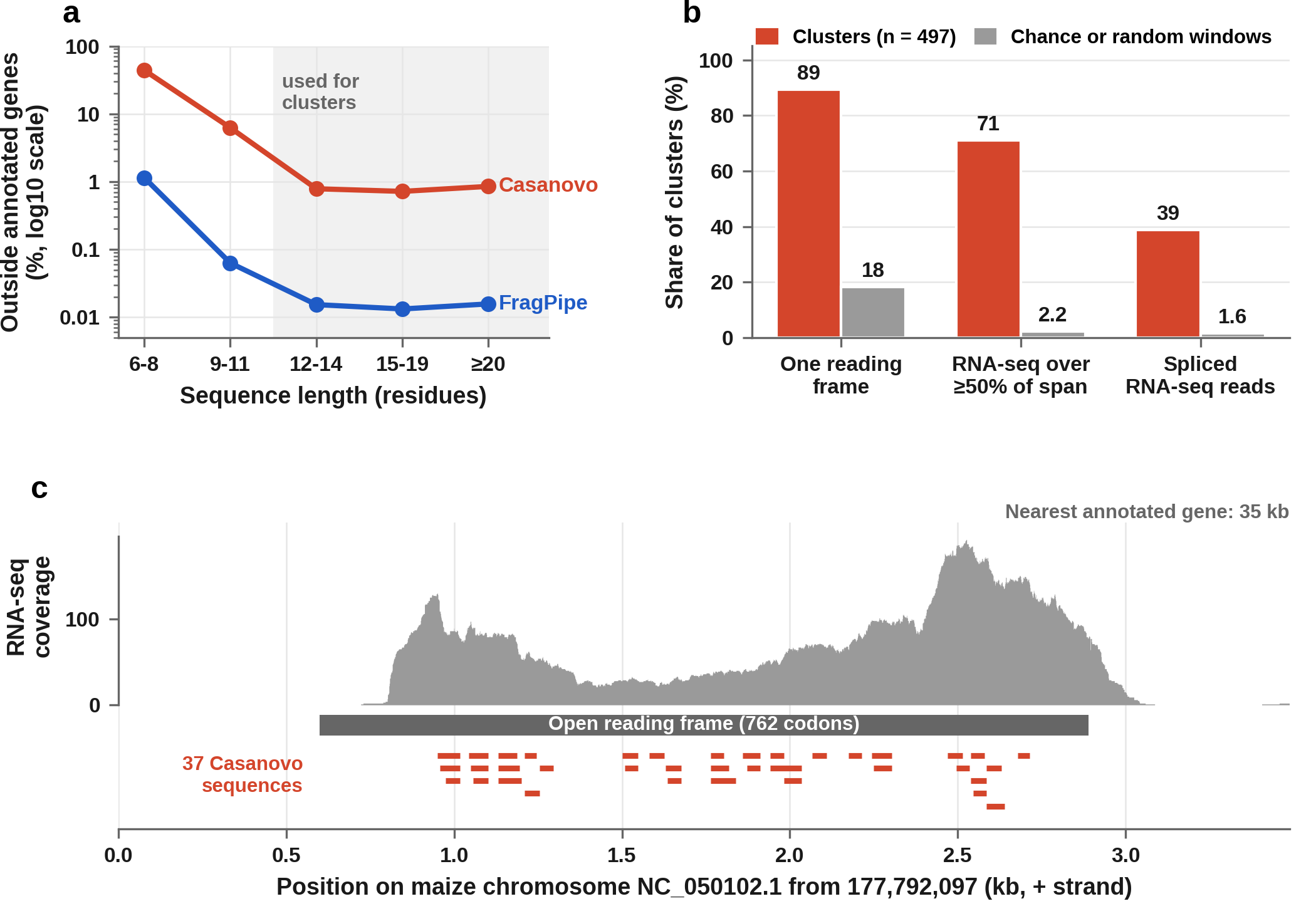

**Figure S1.** Casanovo sequences outside annotated crop genes. (a) Share of Casanovo sequences and FragPipe peptides with a single exact placement outside annotated genes, by length, all crops pooled. Shading marks the lengths used for clusters. (b) Clusters with all sequences in one reading frame, with RNA-seq reads over at least half their span or with spliced reads, compared with random frames or random intergenic windows of the same length. (c) Example maize cluster on NC_050102.1, with RNA-seq coverage, the open reading frame (dark bar) and the 37 Casanovo sequences (red).
